# *BRCA1* mutations drive conserved stromal remodeling and distinctive mesothelial enrichment in high-grade serous ovarian cancer

**DOI:** 10.64898/2026.12.02.770488

**Authors:** Hagar Lavon, Yaniv Stein, Lilach Agemy, Debra Barki, Elizabeth Reznik, Nancy Varice, Michelle Wu, Hunter Green, Qiqi Ye, Ignacio Vázquez-García, Ann E. Walts, Beth Y. Karlan, Sandra Orsulic, David Kelsen, Sohrab P. Shah, Britta Weigelt, Ruth Scherz-Shouval

## Abstract

High-grade serous ovarian cancer (HGSOC) accounts for the majority of ovarian cancer deaths, and frequently harbors *BRCA1/2* mutations. Although *BRCA1/2* mutations are associated with distinct immune microenvironments, their effects on the non-immune tumor microenvironment in HGSOC remain poorly understood. We previously showed that *BRCA*-mutant breast and pancreatic tumors harbor distinct stromal compositions, suggesting that stromal reprogramming may be a conserved feature of *BRCA*-mutant cancers. Here, we integrated single-cell transcriptomics, multiplexed tissue imaging and extracellular matrix (ECM) profiling across multiple patient cohorts, together with metabolomic and 3D experimental models, to identify conserved and HGSOC-specific features of *BRCA1/2*-associated stromal remodeling. *BRCA1*-mutant tumors exhibited reduced myofibroblastic cancer-associated fibroblasts (myCAFs) and fibrillar ECM compared to *BRCA*-wild-type (WT) tumors, consistent with a conserved shift away from myofibroblastic stroma observed in other *BRCA*-associated cancers. Across anatomical sites, they also showed increased representation of inflammatory CAFs (iCAFs) and mesothelial cells within the stromal compartment, identifying mesothelial enrichment as an HGSOC-specific feature. *BRCA1*-mutant cancer cells displayed increased oxidative phosphorylation, fatty acid metabolism, MYC activity and oxidative stress programs, accompanied by reduced TGF-β signaling, and metabolomic profiling further supported alterations in cellular energetics and redox homeostasis. In 3D non-contact and assembloid models, *BRCA1*-mutant HGSOC cells induced inflammatory transcriptional and secretory responses in WT mesenchymal stromal and mesothelial cells. Together, these findings identify a conserved *BRCA*-associated shift away from myofibroblastic stroma and an organ-specific mesothelial component in *BRCA1*-mutant HGSOC, linking a distinct *BRCA1*-associated metabolic and inflammatory cancer-cell state to stromal reprogramming.

## Introduction

High-grade serous ovarian cancer (HGSOC) is the leading cause of death from gynecologic malignancy, with most patients presenting with advanced-stage disease and a 5-year survival rate of only ∼50%^1,2^. Approximately 20% of HGSOCs harbor germline or somatic mutations in *BRCA1* or *BRCA2*, while an even larger fraction exhibits homologous recombination deficiency^3–5^. Beyond their well-established roles in DNA repair and therapeutic response, *BRCA1/2* mutations in the cancer cells confer distinct biological and clinical characteristics, including unique immune microenvironments characterized by altered T-cell infiltration and interferon signaling^6–8^. However, considerably less is known about whether *BRCA* mutations exert similarly broad effects on the non-immune tumor microenvironment (TME), or whether such effects are shaped by organ context.

The non-immune TME comprises diverse stromal populations including fibroblasts, mesothelial cells, and pericytes, which together with the extracellular matrix (ECM) play a critical role in tumor progression, metastasis, and response to therapy^9,10^. Among these populations, cancer-associated fibroblasts (CAFs) are key regulators of tumor behavior and comprise functionally distinct subpopulations, including myofibroblastic CAFs (myCAFs), which deposit and remodel ECM, inflammatory CAFs (iCAFs), which secrete cytokines, chemokines, and complement factors, and antigen-presenting CAFs (apCAFs), which express MHC-II molecules. CAFs can arise from multiple cellular origins, including resident fibroblasts, mesothelial cells, adipocytes, pericytes, and mesenchymal stem cells^11,12^. Although generally considered genomically stable, CAFs are transcriptionally and functionally reprogrammed from these precursor populations in response to signals from neighboring cells and the tumor microenvironment^13–17^. In HGSOC, recent studies have highlighted the functional importance of this stromal heterogeneity, identifying distinct CAF programs that promote immune suppression through complement-dependent recruitment of myeloid cells, induction of regulatory T cells, and inhibition of cytotoxic T-cell activity ^18–20^. Other CAF populations can generate ECM barriers that further restrict therapeutic and immune access into the tumor ^21^. Together, these findings establish the ovarian stroma as an active regulator of the TME, but raise the question of what determines the composition and functional states of these stromal populations in individual tumors.

Recent work from our lab and others has shown that *BRCA* mutations can profoundly influence stromal organization. In pancreatic adenocarcinoma (PDAC), *BRCA1/2*-mutant tumors exhibited a higher ratio of Clu^+^ iCAFs to αSMA^+^ myCAFs compared to *BRCA* WT tumors^22^. Similarly, in breast cancer, *BRCA1/2*-mutant tumors display an increased proportion of S100A4^+^ apCAFs over PDPN^+^ CAFs^14^. More recently, scRNA-seq analysis of breast cancer patient samples further showed an increased proportion of iCAFs in *BRCA1*-mutant tumors compared to *BRCA* WT tumors^23^. Together, these findings suggest that *BRCA* mutations can exert non-cell-autonomous effects on stromal composition across different tumor types. However, it remains unclear whether this phenomenon represents a shared feature of *BRCA*-mutant tumors across cancer types and, importantly, what mechanisms enable *BRCA*-mutant cancer cells to reprogram neighboring non-malignant cells.

The mechanisms by which *BRCA*-mutant cancer cells reprogram the surrounding stroma remain poorly understood. Although *BRCA1* and *BRCA2* are best known for their roles in homologous recombination-mediated DNA repair, their cellular functions extend beyond DNA repair ^24–27^. *BRCA1*, in particular, has additional roles in transcriptional regulation, stress responses and redox programs that could differentially influence the TME ^24–27^. Such functions have the potential to alter the signals secreted by cancer cells and thereby influence the behavior of neighboring stromal populations. Among these processes, metabolic rewiring has emerged as a hallmark of tumor progression and an important driver of cell-cell communication within the TME. CAFs and other stromal cells are highly responsive to metabolic cues, which can shape their activation state, inflammatory phenotype, and ECM production^28,29^. Previous studies have linked BRCA1 deficiency to alterations in cellular metabolism and redox homeostasis, raising the possibility that metabolic changes in *BRCA*-mutant cancer cells may contribute to stromal reprogramming ^24,27,30^. However, whether metabolic crosstalk between *BRCA*-mutant cancer cells and non-immune stromal cells influences the composition and function of the TME remains largely unknown.

Here, we integrated transcriptomic and multiplexed tissue imaging analyses across multiple HGSOC patient cohorts to characterize the non-immune TME associated with *BRCA* mutations. We identify a distinct stromal landscape in *BRCA1*-mutant tumors characterized by enrichment of iCAFs and mesothelial cells, and reduced myCAFs and fibrillar ECM, with reduced fibrillar ECM also observed in *BRCA2*-mutant tumors. Mechanistically, using in vitro 3D co-culture models, we show that *BRCA1*-mutant ovarian cancer cells induce inflammatory signaling in fibroblasts and mesothelial cells, and exhibit alterations in energetic and redox metabolism. Together, these findings identify both conserved and HGSOC-specific features of *BRCA*-associated stromal remodeling and link the *BRCA1*-mutant cancer-cell state to inflammatory reprogramming of the surrounding stroma.

## Methods

### Ethics statement

HGSOC samples were obtained following approval by the Memorial Sloan Kettering Cancer Center (MSK) institutional review board (IRB) protocol # 15-200, the Weizmann Institute of Science IRB protocols #2669-1, and protocol # 2946-1 or the University of California Los Angeles (UCLA) IRB #24-6249 as detailed previously ^31^.

### Human patient samples

Following IRB approval (see above), formalin-fixed paraffin embedded (FFPE) whole tumor sections from 33 HGSOC patients were collected (MSK; Supplementary Table 1). A tumor microarray (TMA) of 42 HGSOC patient samples was obtained under appropriate ethical approval from the UCLA IRB (protocol #24-6249, see above) for the use of biospecimens with linked anonymized clinical data as detailed previously ^31^. All samples included in our analyses were treatment-naïve. Menstrual blood samples for isolation of Menstrual-blood derived stromal cells (MnSCs) were collected from a healthy *BRCA* WT donor, following approval by the Weizmann IRB (protocol # 2946-1).

### Cell culture

UWB1.289 *BRCA1* mutant (CRL-2945) and UWB1.289 *BRCA1*-reconstituted (referred to as *BRCA1*-WT; CRL-2946) human HGSOC cells were purchased from the ATCC and were maintained in Mammary Epithelial Cell Growth Medium (MEGM) BulletKit (CC-3150, Lonza), with 50% MEGM growth medium and 50% RPMI 1640 growth medium (01-100-1A, Sartorius) supplemented with 1% Pen-strep (D910-100ml, Dignovum) and 3% fetal bovine serum (FBS) (A5256701, Gibco). 2mg/ml G418 (11811031, Gibco) was added to the growth media of UWB1.289 *BRCA1* WT cells to maintain *BRCA1* overexpression. MeT-5A immortalized human mesothelial cells were a kind gift from the lab of Prof. Irit Sagi (Weizmann Institute of Science). The cells’ mesothelial identity was verified using quantitative real-time PCR (qPCR; see below). These cells were maintained in Medium-199 (11825015, Gibco) containing 1.5 g/L sodium bicarbonate (0263, J.T.Baker - Avantor), 10% FBS, 10ng/ml epidermal growth factor (0215457180, MP Biomedicals), 400 nM hydrocortisone (02194569-CF, MP Biomedicals), 1ug/ml insulin (02193900-CF, MP Biomedicals), and 20 mM HEPES (03-025-1B, Sartorius).

OVCAR4 human HGSOC cells were obtained from the National Cancer Institute (NCI). The cell line was maintained in RPMI 1640 with 10% FBS and 1% Pen-Strep. KC02-44D hTERT endometrial fibroblasts cell line (SC-6000) was purchased from the ATCC and maintained in DMEM/F12 medium (11320033, Gibco), supplemented with 10% FBS, 1% Glutamax (35050061, Gibco),1% Pen-strep and 2 µg/mL Blasticidin (ant-bl-05. InvivoGen). Cells were routinely monitored for mycoplasma infections. All cells were maintained at 37°C in 5% CO2.

### Menstrual-blood derived stromal cell (MnSCs) isolation and validation

Menstrual blood samples were collected from a healthy *BRCA* WT donor, and MnSCs were isolated using a published protocol ^32^. Briefly, menstrual blood was collected on the first or second day of menses into sterile tubes containing 5ml collection solution (PBS, 1% P/S, 1% Fungin (ant-fn-1, InvivoGen)) and stored up to overnight at 4°C prior to processing. For cell isolation, menstrual blood was gently layered over 3ml Ficoll solution (17-1440-03, GE Healthcare Life Sciences – Cytiva) and centrifuged for 30min at 250g to remove the red-blood cells. The cell-containing supernatant was collected and incubated with red blood cell lysis buffer (420301, BioLegend) for 5min to further remove any residual red blood cells. Cells were subsequently washed with PBS, centrifuged again at 250g for 5min, and seeded into 25mm flasks. MnSCs were maintained in DMEM/F12 medium supplemented with 10% FBS, 1% Glutamax and 1% Pen-strep. MnSCs were used for a maximum of 20 passages.

Following the first passage, the stromal phenotype of MnSCs was validated using qPCR (see below) and flow cytometry. For flow cytometry analysis, single cell suspensions were incubated with antibodies for EPCAM, CD45 and PDPN for 30 min on ice (See Supplementary Table 2 for details). Single-stain controls were used for compensation of spectral overlap between fluorescent dyes. Fixable dye Zombie NIR (BioLegend, 423105) was used for exclusion of dead cells. MnSCs were negative for CD45 and EPCAM and exhibited high expression of PDPN.

MnSCs fibroblast identity was additionally confirmed by qPCR, demonstrating low or undetectable expression of the epithelial/mesothelial markers *EPCAM*, *CDH1*, *KRT5* and *KRT7*, and positive expression of the fibroblast-associated genes *LUM* and *DCN*.

MeT5A mesothelial cell identity was confirmed by qPCR, demonstrating low or undetectable expression of *EPCAM*, *CDH11* and KRT7 and positive expression of *KRT5*, *CALB2, LUM* and *DCN.* For both analyses, MnSCs and MeT5A were compared to the verified OVCAR4 HGSOC cell line and the KC02-44D hTERT endometrial fibroblasts cell line, as negative and positive controls, respectively (See Supplementary Table 3 for primer information).

### Single cell RNA-seq data analysis

We reanalyzed a published scRNAseq dataset of human HGSOC from Vazquez-Garcia et al ^6^ using the Seurat pipeline (v5) ^33,34^. A filtered, post-quality control dataset, provided in RDS format by the original authors (Synapse accession number syn5109188), comprising 929,690 cells across 41 patients and multiple tumor sites was utilized for this analysis. To map the global cellular landscape, while maintaining computational feasibility, we applied a stratified proportional random sampling to extract a 50% subsample from each patient resulting in a total of 464,844 cells. For cancer-cell-specific analyses, two patients were excluded due to substantially lower cell counts compared to the rest of the cohort (SPECTRUM-OV-054 with 36 cells and SPECTRUM-OV-090 with 117 cancer cells), resulting in 39 patients. To achieve maximum transcriptomic resolution for the non-immune stromal compartment, we directly extracted all mesenchymal cells from the fully intact original dataset. For this, we used Seurat’s FindTransferAnchors and TransferData functions to predict cell identities using the subsample’s labeled cells as reference, with a transfer_score (prediction confidence) kept per cell. The full stromal object was then independently re-clustered de novo. Using the full-gene assay, 2,000 highly variable genes were recomputed within the stromal compartment alone, followed by scaling, PCA (50 components), Harmony batch correction across patients and Louvain clustering. Minor contaminating populations (EMT-like cancer cells, endothelial cells, immune doublets), were excluded from downstream analysis. Patient SPECTRUM-OV-31 which had only 31 stromal cells was excluded, resulting in a total of 157,382 cells from 40 patients. Harmony integration was used to correct for patient-specific effects. Applying the same pipeline used for the non-immune stroma, we isolated the complete immune cell subset from the original dataset, retaining all 41 patients for downstream analysis.

To validate findings from the Vazquez-Garcia et al. dataset, we analyzed an independent HGSOC scRNA-seq dataset from Zhang et al. ^35^, GSE165897, comprising 11 patients from different tumor sites (See Supplementary Table 5 for details). Only treatment-naïve samples were included in the analysis. Data were processed using the same analysis pipeline and parameters applied to the Vazquez-Garcia dataset to ensure consistency across cohorts, with one modification: because pericytes initially co-clustered with endothelial cells rather than the mesenchymal subset in the global dataset, this mixed cluster was manually sub-clustered to extract the pericyte population. These isolated pericytes were then integrated into the downstream mesenchymal subclustering analysis.

#### Cluster specific marker identification

Cluster specific markers were identified using the U-method Find Unique Markers algorithm ^36^. Briefly, the U-method compares the probability of a gene to be expressed within a given cluster (Pi) with its highest probability of expression across other clusters (Po), enabling the identification of cluster-specific expression signals independently of their expression magnitude. Markers were selected using a U score ≥ 0.2 threshold. For identification of stromal population markers, the Dividing and Hypoxic clusters were excluded (omitCluster) from the final U-method calculation because these clusters comprised cells of mixed origin and therefore reduced the specificity of cluster-level marker detection.

### Pathway and transcription-factor enrichment analysis

To identify pathways characteristic of each stromal subtype independent of *BRCA* mutation status, we performed over-representation analysis (ORA) on cluster-defining marker genes identified using Seurat’s FindAllMarkers(). Marker lists were filtered to adjusted p-value ≤ 0.05, average log2 fold-change ≥ 0.6, and percent-expressing difference (pct.1 − pct.2) > 0, yielding a high-confidence gene set per cluster. ORA was performed using clusterProfiler^37^ (v4) enricher() against Hallmark ^38^, C7 ImmuneSigDB ^39^, enrichKEGG() against KEGG pathways ^40^, ReactomePA::enrichPathway() against Reactome ^41^, and enrichGO() against Gene Ontology, each with the union of all tested genes across clusters as the statistical background, Benjamini-Hochberg (BH) correction to control the false discovery rate (FDR), and p-adjust/q-value cutoffs of 0.05/0.2. GO:BP results were further reduced using clusterProfiler::simplify() (semantic similarity cutoff = 0.7) and filtered to terms with ontology depth ≥ 3 to remove overly generic parent terms. Results from all six databases were pooled per cluster and ranked by adjusted p-value to identify the top enriched pathways defining each stromal subtype. For each cell-type comparison across *BRCA* groups, raw counts were aggregated to generate per-patient pseudobulk expression profiles. Pseudobulk counts were normalized using the trimmed mean of M-values (TMM) method implemented in edgeR (v4.4.0) ^42^, and differential expression between patient *BRCA* groups was assessed using limma-voom (v3.62.1)^43^ with empirical Bayes moderation of variance estimates. Gene-level differential expression statistics were used for gene set enrichment analysis (GSEA), using fgsea (v1.32.2)^44^. Enrichment was assessed against the Hallmark collection^38^, Reactome ^41^, and GO:BP ^45,46^ accessed via msigdbr ^47^ (v26.1.0). For comparisons according to *BRCA* status, each *BRCA* group was tested against the remaining groups. BH-FDR correction was applied. Transcription-factor activity was inferred independently of pathway enrichment using the univariate linear model (ULM) implemented in decoupleR (v2.12.0) ^48^, with CollecTRI regulon networks ^49^ used to define TF-target relationships.

#### Per-patient pathway scoring and correlation analyses

To assess relationships between continuous cancer-cell signaling states (e.g., MYC, OXPHOS, ROS, TGF-β pathway activity) and stromal or immune cell states across patients, single-cell pathway activity was quantified using Seurat’s AddModuleScore. Scores were then aggregated by patient and cellular compartment to generate one pathway activity score per patient per compartment. Gene sets included the full Hallmark collection^38^, Reactome ^41^, and GO:BP ^45,46^ accessed via msigdbr ^47^. Per-patient associations between cancer cell pathway activity and pathway or functional scores in stromal and immune compartments (e.g., cancer-cell OXPHOS/MYC/ROS activity versus stromal or immune pathway/ligand-production scores) were assessed across patients using Spearman rank correlation.

#### Statistical testing and multiple-comparisons correction

Differences in per-patient pathway and TF activity scores across the four *BRCA* groups were assessed using the Kruskal-Wallis rank-sum test. When the omnibus test was significant, pairwise comparisons were performed using Dunn’s post hoc test. BH-FDR correction was applied, performed separately within each predefined family of related hypotheses.

### Multiplexed Immunofluorescent (MxIF) and image analysis

FFPE whole tumor sections (5µm) from 33 HGSOC patients (MSK, Supplementary Table 1), and a TMA containing FFPE tumor sections from 42 previously published HGSOC patients ^31^ (UCLA, Supplementary Table 6) were subjected to MxIF. The UCLA TMA contains primary, metastatic and post-treatment recurrence cores. Only primary and metastatic samples with known BRCA status (n=23 patients) were used for the analysis, recurrence samples were excluded. FFPE sections were deparaffinized and fixed in 10% neutral buffered formalin. Antigen retrieval was performed using either citrate buffer (pH 6.0) or Tris-EDTA buffer (pH 9.0). Following antigen retrieval slides were bleached to reduce background signal for 2 cycles of 45 minutes each in bleaching solution (PBS, 4.5% H_2_O_2_ and 20mM NaOH) under LED light (10,000 LUX). Following washing sections were blocked with 10% BSA + 0.05% Tween 20 and primary antibodies were diluted in 2% BSA in 0.05% PBST. MxIF staining was performed using OPAL reagents (Akoya Biosciences) according to the staining conditions detailed in Supplementary Table 2: following primary antibody incubation, sections were washed with 0.05% PBST, incubated with secondary antibodies conjugated to HRP, washed again, and incubated with OPAL reagents. Antibody stripping and antigen retrieval were then performed before initiation of the subsequent staining cycle. After completion of all antibody cycles, sections were counterstained with DAPI (BioLegend, 422801) and mounted using Immu-Mount (#9990402, Thermo Scientific).

Full slide images were acquired using a Phenocycler scanner, using a X20 objective (Akoya Biosciences).

#### Cell segmentation, classification and analysis

QuPath software (V0.6) ^50^ was used for image analysis. All cells of the whole tissue sections (whole slide ROI) were segmented using the cell detection function with the following parameters: nuclei segmentation using the DAPI channel, pixel size 0.5um, background radius 5um, cell expansion 2um). Cell classification was done using the object classification function for each channel individually based on training images composed of 3-4 500×500µm sampled areas from each sample. The individual classifiers were then merged into a composite classifier and applied on the full segmented images. Cell types were assigned post object classification into six mutually exclusive lineage classes using a hierarchical, rule-based classifier applied in the following priority order: PAX8^+^/EPCAM^+^ cells were classified as cancer cells; PAX8^-^/EPCAM^-^/CD45^+^ cells were classified as immune cells; PAX8^-^/EPCAM^-^/CD45^-^ were classified as stroma. Of these PAX8^-^/EPCAM^-^/CD45^-^ stromal cells, αSMA^+^/PDPN^+^ were classified as myCAFs, αSMA^-^/WT1^+^ were classified as mesothelial cells, and αSMA^-^/ADH1B^+^ were classified as iCAFs. Cancer-cell classification was applied using a permissive PAX8/EPCAM channel threshold, such that cells positive for the cancer-cell marker channel were assigned to the cancer-cell compartment before stromal classification and were excluded from subsequent stromal classification.

#### Spatial distance analysis

To characterize the cellular identity of the tumor-stroma interface independent of absolute cell-type abundance, we quantified the relative frequency of proximal interactions between cancer cells and each stromal subpopulation (myCAF, iCAF, and Mesothelial cells). Proximal interactions were defined as any two cells with centroids within 30 μm of one another. For each sample, interactions involving each stromal subtype were expressed as a percentage of all cancer–stroma interactions involving these three populations. Differences in boundary composition between *BRCA* status groups were assessed using the Kruskal-Wallis test, with BH correction applied across the three cell types. Post-hoc pairwise comparisons used Wilcoxon rank-sum tests, BH-corrected.

### Pentachrome staining and image analysis

Movat pentachrome staining was performed on FFPE tumor sections from 33 HGSOC whole-slide samples using the Movat Pentachrome Stain Kit (MPS-1, ScyTek) according to the manufacturer instructions. The slides were imaged with the Pannoramic Scan II scanner (3DHISTECH), using a ×20/0.8 objective.

Four samples were excluded from the analysis due to tissue loss, resulting in 29 evaluable samples. Whole slide images were analyzed using Fiji ImageJ ^3^ (V15.3). For the quantification of individual tissue components, color thresholding (Color Threshold tool, MaxEntropy method, YUV color space) was used to generate masks corresponding to their characteristic staining: Black, elastin/nuclei; Turquoise, Hyaluronic acid; red, muscle collagen; purple, cytoplasm; yellow, non-muscle collagen; and deep blue, acidic mucins. The total classified tissue area was calculated by summing the pixel counts across all measured staining classes, ensuring that areas of negative space were excluded from the analysis. To account for inter-sample variance in staining intensity and hue, the multi-point tool was utilized on the full-color images to manually select specific color shades for each matrix component. Due to the manual intervention required, image processing and gating were conducted completely blinded to sample identity and *BRCA* mutational status. Finally, the pixel count for each component mask was divided by the total number of classified tissue pixels.

### Second harmonic generation (SHG) imaging and analysis

#### Image acquisition

FFPE HGSOC slides (5µm) were deparaffinized and imaged by SHG microscopy using an upright Leica TCS SP8 MP microscope, equipped with external non-descanned HyD detectors (NDD HyD) and an acusto optical tunable filter (Leica microsystems CMS GmbH). SHG was excited at 885 nm using a tunable femtosecond laser (Coherent vision II, 680–1080 nm; Coherent GmbH USA), and emission was collected using an external NDD HyD detector through a 440 nm long pass filter. Transmitted light was simultaneously collected using a PMT detector in transmission position to visualize general morphology. Images were acquired using an HC PL APO 20X/0.75 CS2 objective and a 8 kHz resonant scanner at 1024 × 1024 (XY) resolution and the following parameters: scan speed, 8000 Hz; zoom, 1.3; line average, 32; bit depth, 8. The acquired images were visualized using LASX software (Leica Application Suite X; Leica microsystems CMS GmbH).

#### Collagen alignment analysis

Analysis of the images for collagen structure was done using the TWOMBLI plugin (v1) ^51^ for Imagej/Fiji (v15.3p)^52^. Analysis was performed using the default parameters according to the TWOMBLI documentation. For each patient sample 5-7 fields of view (FOVs) were acquired. A uniform threshold was applied across all images. The pipeline was used to calculate specific ECM metrics per FOV: fiber alignment, curvature, and high-density matrix areas. These FOV-level metrics were subsequently averaged to generate a single composite score per patient. Statistical differences in collagen metrics across the *BRCA* status groups were evaluated using a one-way ANOVA followed by Tukey’s multiple comparisons test.

### Metabolomics

#### Metabolite extraction

Extraction and analysis of polar metabolites and lipids were performed according to previously described methods ^53,54^, with minor modifications. UWB1.289 *BRCA1* mutant and UWB1.289 *BRCA1* WT cells (2*10^6^ per sample) were washed with ice-cold PBS and lysed in 50% methanol in water, rapidly scraped into an Eppendorf tube and kept at -80°C until further processing. Then, the samples were dried in a SpeedVac for two hours and lyophilized. The resulting dry samples were extracted with 1 mL of a pre-cooled (−20°C) homogeneous mixture of methanol:methyl-tert-butyl ether (MTBE) at a 1:3 (v/v) ratio. Samples were briefly vortexed and then sonicated for 30 minutes in an ice-cold sonication bath, with brief vortexing every 10 minutes. Subsequently, 0.5 mL of UPLC-grade water (DDW):methanol (3:1, v/v) containing C13- and N15-labeled amino acid standards (Sigma-Aldrich, 767964; (1:1500)) was added. After thorough vortex and centrifugation, the upper organic phase was discarded. The remaining polar phase underwent a second extraction with an additional 0.5 mL of MTBE. Polar extracts from both extractions were transferred into separate tubes, dried under a gentle nitrogen stream, and stored at −80°C.

#### LC-MS Analysis of Polar Metabolites

Dried polar extracts were resuspended in 120 µL methanol:DDW (50:50), centrifuged twice, and 80 µL were transferred to HPLC vials. Metabolite profiling was performed using an Acquity I-class UPLC system (Waters) coupled to a Q Exactive Plus Orbitrap™ mass spectrometer (Thermo Fisher Scientific), operating in negative ionization mode. Chromatographic separation was conducted using a SeQuant Zic-pHilic column (150 mm × 2.1 mm) with a SeQuant guard column (20 mm × 2.1 mm) (Merck). Mobile phase B consisted of acetonitrile, while mobile phase A comprised 20 mM ammonium carbonate with 0.1% ammonium hydroxide in DDW:acetonitrile (80:20, v/v). The flow rate was 200 µL/min with the column temperature maintained at 45°C. The gradient conditions were: 0–2 min at 75% B; linear decrease to 25% B by 14 min, maintained until 18 min; increased to 75% B at 19 min, held for 4 min, and maintained at 75% B until 23 min. Injection volume: 2 µL.

Mass spectral data were acquired within an m/z range of 70–1050 using heated electrospray ionization (HESI) in negative mode. Ion source parameters included capillary temperature at 325°C, spray voltage at 3.25 kV, sheath gas flow rate at 40, auxiliary gas flow rate at 10 (arbitrary units), and auxiliary gas temperature at 50°C. MS1 spectra were acquired at a resolution of 35,000 FWHM, with data-dependent MS/MS acquisition conducted using an isolation window of 3 m/z and a resolution of 17,500 FWHM.

#### Polar metabolite data analysis

Data processing was performed using TraceFinder (Thermo Fisher Scientific) software. Detected compounds were identified by their retention times, and fragments were verified using an in-house-generated mass spectral library. Relative levels of polar metabolites were normalized to the internal standards and protein content of the original samples.

### Assembloid culture for ELISA

Assembloids were generated by mono-, co- or tri-culturing UWB1.289 *BRCA1* mutant or *BRCA1* WT cancer cells, menstrual blood-derived human stromal cells (MnSCs) and human mesothelial cells (MeT-5A) in 96-well ultra-low-adhesion plates (7007, Corning). A total of 150,000 cells were seeded per well at 1:1 ratio for co-culture or 1:1:1 ratio for tri-culture in MnSCs growth medium (see cell culture methods) supplemented with 10% growth factor reduced Matrigel (354230, Corning). Assembloids were allowed to form for 24 hours, after which the medium was replaced with OptiMEM and left for 24hrs for IL8 measurement or 72hrs for IL1β and IL6 before collection for ELISA. All supernatants were kept at −80°C until analysis. Secreted IL-8, IL-6, and IL-1β were quantified using human ELISA kits for IL8 (*CXCL8*) (900-K18K, Peprotech), IL6 (900-K16K, Peprotech) and IL1β (437004, BioLegend), according to the manufacturers’ instructions. Cytokine concentrations were calculated from standard curves and reported as pg/mL. Plates were analyzed on a Cytation 5 microplate reader (BioTek) by measuring optical density at 450 nm (corrected at 570 nm) for IL-1β, and at 405 nm (corrected at 650 nm) for IL-6 and IL-8. Three independent experiments were conducted, each consisting of three technical replicates per condition. Cytokine concentrations were analysed separately for each experiment. Within each culture condition, *BRCA1*-mutant and *BRCA1*-WT cells were compared using planned contrasts of the group means. Contrasts used Welch standard errors and Satterthwaite degrees of freedom, to allow for different variances between conditions. p-values were adjusted with the Holm method across the four culture conditions. Comparisons within the same culture condition involve equal numbers of cancer and stromal cells, so no correction for cell number was required. We also tested whether co-culture changed the difference between genotypes beyond what was expected from the cell numbers; this effect was not consistently significant across experiments.

### Contactless triculture and qPCR analysis

UWB1.289 *BRCA1* WT or mutant cancer cells, MnSC-derived fibroblasts and human mesothelial MeT-5A cells were embedded separately in Matrigel droplets within the same well, allowing exchange of soluble factors while preventing direct contact between cells. For each cell type, 45,000 cells were embedded in a 40ul Matrigel droplet, for a total of three separate droplets per well in a 6-well plate. Matrigel was allowed to polymerize for 30min in 37°C, after which 5ml of MnSCs growth media (see cell culture methods) was added and cells were left to recover overnight. The following day, the medium was replaced with OptiMEM (31985070, Gibco) to minimize interference from FBS-derived metabolites, and cells were left for 72hrs before harvesting each cell type individually for RNA extraction and subsequent qPCR analysis. For RNA extraction from each cell type individually the cell containing Matrigel drops were lifted using a cell lifter into an Eppendorf tube, left on ice for 10 minutes to allow for partial Matrigel depolymerization after which 1ml of TRIzol regent was added, samples were kept in −80°C until RNA extraction. Experiments were repeated 3 times, each with at least 3 technical replicates.

### Quantitative real-time PCR

RNA was extracted from cells using BioTri TRIzol reagent (959758027100, BioLab) according to the manufacturer’s instructions. cDNA was synthesized from 0.5 μg total RNA per sample using the high-capacity cDNA reverse transcription kit (4368814, Applied Biosystems). qPCR was performed using SyGreen Blue Mix (PB20.16-51, qPCRBIO) on a QuantStudio5 qPCR system (Applied Biosystems). Primer sequences are provided in Supplementary Table 3. Gene expression was normalized to the housekeeping genes *ACTB* or *GAPDH* as indicated.

### Statistical analysis

Computational and statistical analyses were performed using GraphPad Prism (11.0.2, GraphPad Software), R (4.4.3, R Foundation for Statistical Computing) and Python (3.9.13). The statistical tests performed for each experiment are noted in the corresponding Figure legends. Statistical significance for all tests is at a threshold of p < 0.05.

### Multivariate analysis

To assess whether anatomical site confounded associations with *BRCA* status, sample-level proportions were logit-transformed and analyzed using linear regression with *BRCA* status (WT, *BRCA1*, or *BRCA2*) as the primary predictor. Models were fit without adjustment, with adjustment for anatomical site, and, for the MSK cohort, with additional adjustment for patient age. For datasets containing multiple samples per patient (UCLA primary and metastatic tumors; Vazquez-Garcia scRNA-seq, samples with ≥50 stromal cells), linear mixed models with a patient-specific random intercept were used. Log2-transformed ratios were modelled directly. For proportion outcomes, coefficients were exponentiated and are reported as odds ratios with 95% confidence intervals (CI): effects for log2-ratio outcomes are reported as differences in mean log2 ratio with 95% CIs.

### Data availability

Publicly available datasets analyzed in this study are available in the Synapse database (accession number syn5109188) and the Gene Expression Omnibus (GEO) with accession code GSE165897.

Generative AI tools (Anthropic Claude and Google Gemini) were used to assist with language editing, code debugging, code documentation, and implementation based on pseudocode designed by the authors. All generated code was independently reviewed, tested and validated by the authors prior to use in the study, and the authors take full responsibility for the final content of the work.

## Results

### scRNA-seq analysis identifies mesothelial cells as a major inflammatory stromal population in HGSOC

To define the composition of the non-immune stroma of HGSOC, we re-analyzed a published scRNA-seq data set ^6^ comprising samples from multiple tumor sites of 41 advanced stage HGSOC patients, including *BRCA* WT, *BRCA1* mutant, *BRCA2* mutant, and homologous recombination deficiency (HRD) *BRCA* WT tumors. Seurat clustering followed by UMAP visualization of a 50% subsample of the dataset (464,844 cells) revealed eight major cell populations (Figure 1A). To identify cluster-specific gene signatures and assign cell-type identities we applied the U-method ^36^, a probability-based algorithm recently developed in our lab for the identification of uniquely expressed genes (UEGs). The U-method compares the probability of expression of each gene within a given cluster to its highest expression probability across all other clusters, thereby identifying cluster-specific markers. This approach enabled assignment of canonical cell identities and identified two non-immune stromal compartments - mesenchymal cells and endothelial cells (Figure 1B, Supplementary Table 4).

**Figure 1.**
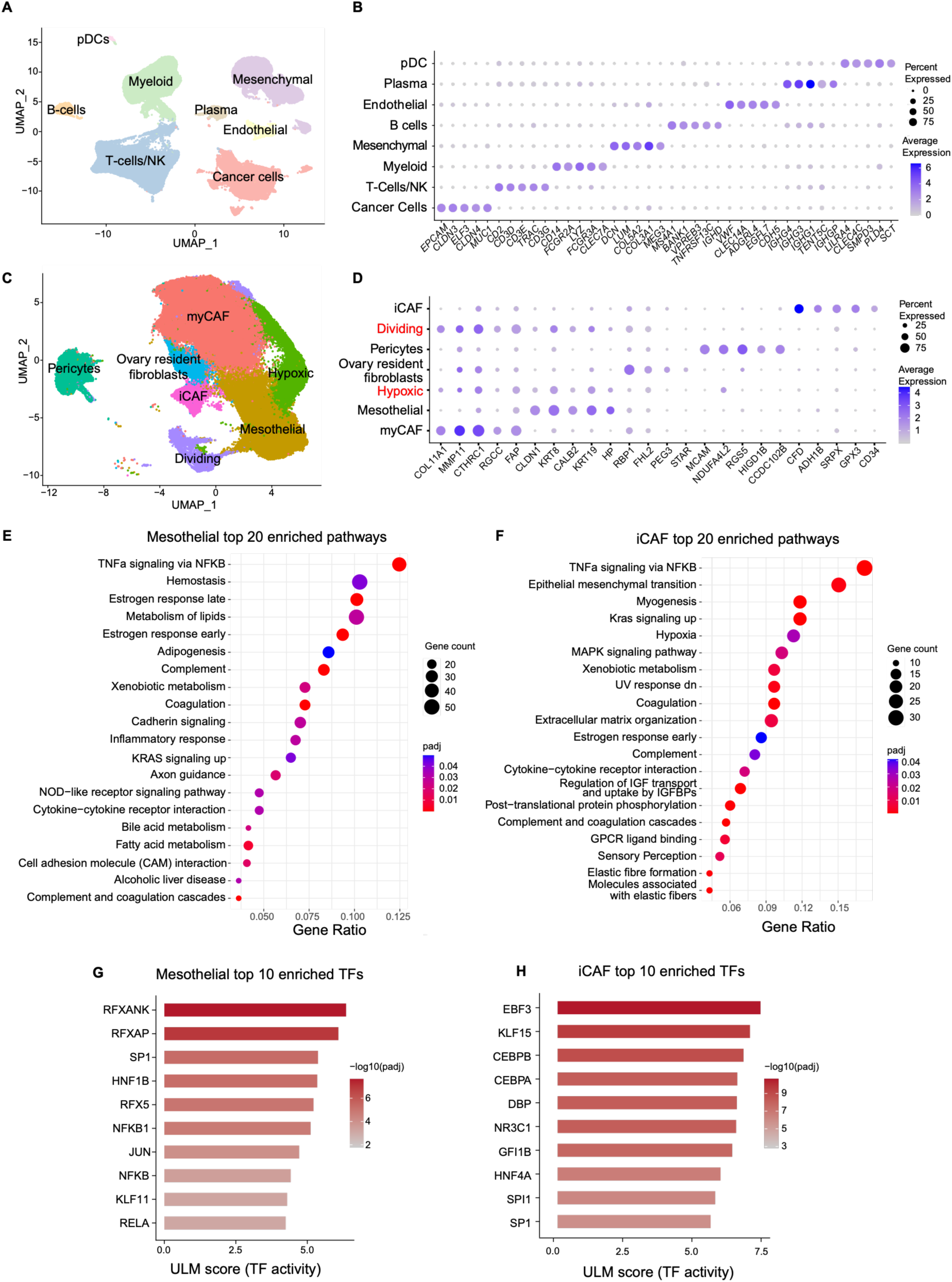
Mesothelial cells constitute a major HGSOC stromal population characterized by inflammatory transcriptional programs. **(A)** UMAP visualization of 464,844 cells integrated from 41 patients and representing a 50% subsample of the published HGSOC scRNAseq dataset from Vazquez-Garcia et al. ^6^, colored by major cell lineage. **(B)** Dot plot displaying the top five uniquely expressed genes (UEGs) for each lineage, defined using the U-method algorithm. **(C)** Subclustering of 157,382 mesenchymal cells using Seurat and UMAP visualization of the scRNA-seq dataset. **(D)** Dot plot displaying the top five UEGs, where available, for each major stromal population (myCAFs, mesothelial cells, resident ovarian fibroblasts, pericytes and iCAFs) defined using the U-method algorithm. Mixed clusters excluded from the U-method calculation are marked in red (Hypoxic and Dividing cells, see Methods). **(E-F)** ClusterProfiler ^37^ pathway enrichment analysis for **(E)** mesothelial cells and **(F)** iCAFs. **(G-H)** CollecTRI ^49^ TF activity analysis of **(G)** mesothelial cells and **(H)** iCAFs. Benjamini-Hochberg (BH) false discovery rate (FDR) correction was applied for all pathway and TF activity analyses.

To characterize the mesenchymal stromal compartment at higher resolution, we extracted the full mesenchymal sub-cluster from the original data (157,382 cells) and performed subclustering. Applying the U-method, we identified five major stromal populations: myCAFs (expressing *MMP11, CTSK, CTHRC1*), mesothelial cells (*CLDN1, HP, PTGIS*), iCAFs (*CFD, ADH1B, GPX3*), resident ovarian fibroblasts (*RBP1, STAR*), and pericytes (*MCAM, NDUFA4L2, RGS5*) together with two clusters defined primarily by their cell states: hypoxic stroma (*CA9, VEGFA, SLC2A1*) and dividing cells (*CENPF, PCLAF, MKI67*; Figure 1C-D, Supplementary Figure 1A, and Supplementary Table 4). Notably, mesothelial cells represented the second-largest stromal population after myCAFs, whereas iCAFs, which constitute a prominent CAF population in many carcinomas ^11,55,56^, represented only a minor fraction of the HGSOC stroma. While mesothelial cells were more abundant in omental and ascites samples, cells from adnexal and omental tumors occupied the same transcriptional space and did not segregate by anatomical site (Supplementary Figure 1C and Supplementary Table 4), suggesting that they represent a transcriptionally coherent HGSOC stromal population across anatomical sites.

Mesothelial cells are highly plastic and have been shown to acquire distinct stromal phenotypes, including inflammatory, antigen-presenting and myofibroblastic states, depending on tumor context^57–62^. Given their prominent representation in HGSOC, we sought to characterize their transcriptional programs within the HGSOC stroma. To this end, we performed pathway enrichment and transcription factor (TF) activity analyses across stromal populations. Mesothelial cells were enriched for inflammatory programs, including NF-κB activation, complement and coagulation as well as metabolic pathways (Figure 1E and Supplementary Table 4). iCAFs also displayed enrichment of inflammatory pathways, together with mesenchymal programs including myogenesis and extracellular matrix (ECM) organization (Figure 1F). Despite the apparent overlap at the pathway level, TF activity analysis distinguished the two populations. Mesothelial cells showed increased activity of regulators associated with inflammation and antigen presentation, including NFKB and RFXAP (Figure 1G). Consistent with these programs, the mesothelial cluster exhibited high expression of inflammatory cytokines and chemokines such as *IL6*, *IL1B* and *CXCL8* as well as the MHC-II gene *HLA-DRA* (Supplementary Figure 1D-E). Conversely, iCAFs showed increased activity of TFs associated with adipogenic differentiation, stemness and stress responses such as KLF15, CEBPB and CEPBA (Figure 1H), together with expression of fibroblast progenitor-associated markers including *DPT*, *PI16*, and *CD34* (Supplementary Figure 1F). Analysis of the leading-edge genes underlying shared inflammatory pathways further supported the distinctions between these populations (Supplementary Table 4): mesothelial cells expressed immune activating cytokines and chemokines, including *IL1A, IL1B, IL18, CXCL6* and *CXCL8*, whereas the corresponding programs in iCAFs were predominantly associated with cellular stress, including *FOS, JUN, ATF3, IER2, NFE2L2*. Thus, despite sharing enrichment of broadly defined inflammatory pathways, mesothelial cells and iCAFs exhibit distinct transcriptional programs, with mesothelial cells displaying a prominent immune-activating program and iCAFs exhibiting stress-associated and adipogenic features.

To validate these observations in an independent cohort, we analyzed an additional scRNA-seq dataset from Zhang et al. ^35^ comprising treatment-naïve samples from 11 patients with advanced stage HGSOC (Supplementary Figures 1G-H and Supplementary Table 5). Although this dataset contained substantially fewer mesenchymal cells (3354 cells) it showed a similar stromal composition: iCAFs constituted one of the smallest populations, whereas mesothelial cells represented the second-largest population following myCAFs (Supplementary Figure 1G), and exhibited enrichment of inflammatory transcriptional programs (Supplementary Table 5), consistent with the findings in Vazquez-Garcia cohort. Together, these analyses identify mesothelial cells as a major stromal population in HGSOC characterized by inflammatory transcriptional programs.

### *BRCA1*-mutant HGSOC exhibits a distinct stromal composition with reduced myCAFs and enrichment of mesothelial cells and iCAFs

Our transcriptional analysis identified mesothelial cells as a prominent inflammatory stromal population in HGSOC. To determine whether the abundance of mesothelial cells and other stromal populations differed according to *BRCA* status, we performed multiplex immunofluorescence (MxIF) staining on an independent cohort of 33 FFPE HGSOC samples from patients, including both adnexal and omental samples (*BRCA* WT n=16, *BRCA1* mutant n=10 and *BRCA2* mutant n=7; Figure 2A-B; Supplementary Table 1). Cell identities were assigned using combinations of positive and negative markers derived from the scRNA-seq analysis ^6^ (Supplementary Figure 2A-B). Image analysis and cell classification were performed using QuPath ^50^. *BRCA1* mutant tumors exhibited a significantly lower proportion of non-immune stroma than *BRCA*-WT tumors (Figure 2C), whereas the proportions of cancer and immune cells did not differ significantly across *BRCA* groups (Figure 2D-E). Within the stromal compartment (EPCAM^-^/PAX8^-^/CD45^-^), *BRCA* WT tumors were significantly enriched for myCAFs (Figure 2F), whereas *BRCA1* mutant tumors exhibited higher proportions of mesothelial cells (Figure 2G) and iCAFs (Figure 2H) as well as higher iCAF/myCAF and mesothelial cell/myCAF ratios (Supplementary Figure 2C-D). Because stromal composition in HGSOC can vary by anatomical site, we next asked whether differences in sampling site could account for the BRCA-associated stromal phenotype. In multivariable analyses adjusting for anatomical site, *BRCA1*-mutant tumors remained relatively depleted of myCAFs and enriched for iCAFs and mesothelial cells, indicating that the stromal composition of *BRCA1*-mutant tumors remains distinct from that of *BRCA*-WT HGSOCs across anatomical sites (Supplementary Table 1).

**Figure 2.**
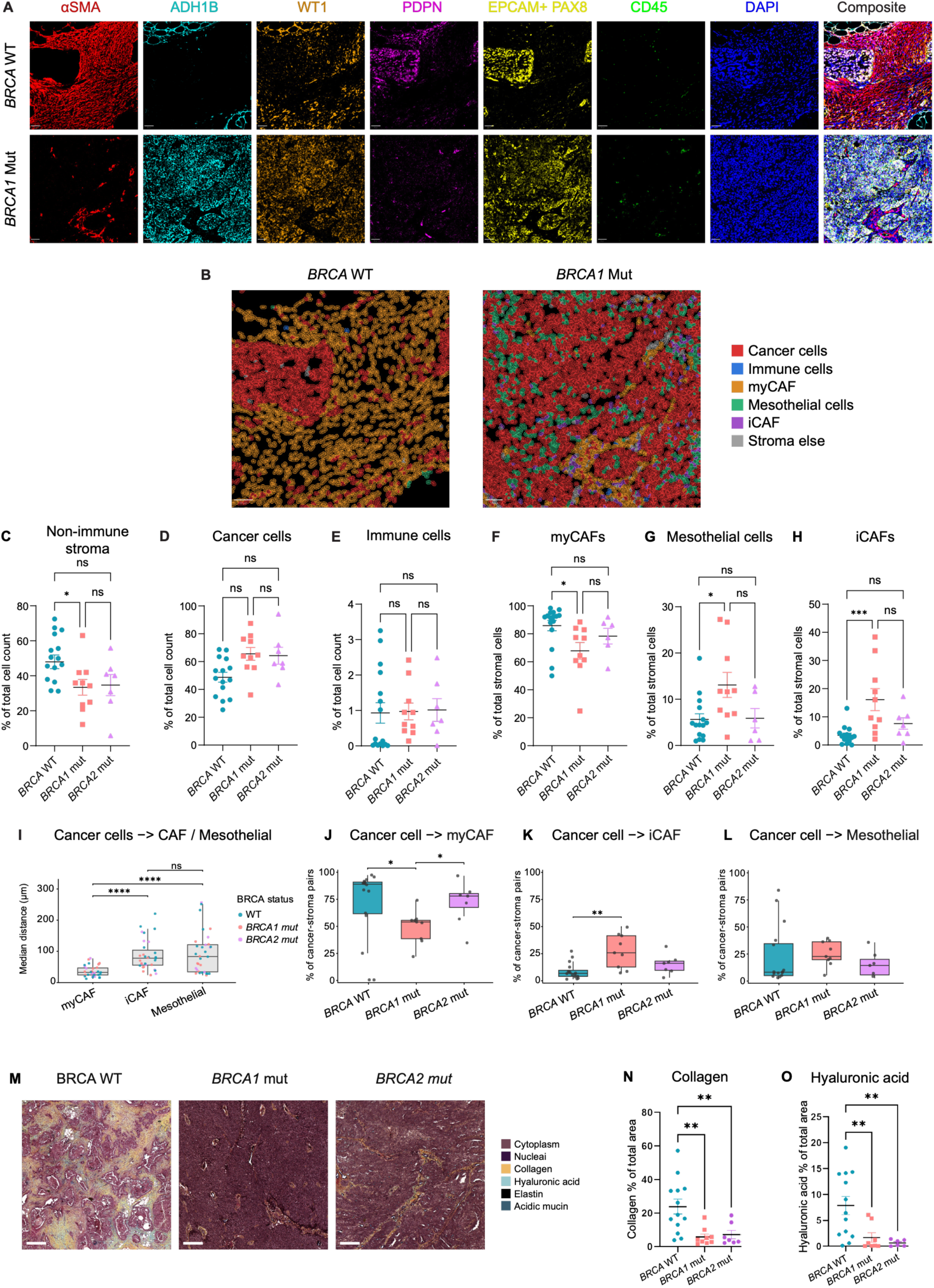
*BRCA1*-mutant HGSOC is enriched for mesothelial cells and iCAFs and exhibits reduced fibrillar ECM deposition. Multiplexed immunofluorescence (MxIF) and pentachrome staining were performed on FFPE sections from a cohort of HGSOC patients. For MxIF: *BRCA* WT, n=16; *BRCA1* mut, n=10; *BRCA2* mut, n= 7. For Pentachrome staining: *BRCA* WT, n=13; *BRCA1* mut, n=9; *BRCA2* mut, n= 7 (4 samples were excluded from the pentachrome staining analysis due to tissue loss during staining). **(A)** Representative MxIF images of FFPE sections from *BRCA* WT and *BRCA1* mutant HGSOC tumors stained for αSMA, ADH1B, WT1, PDPN, PAX8+EPCAM, CD45 and DAPI. Scale bar=50μm. **(B)** Representative cell classification maps generated from the MxIF images, showing the indicated cell types in *BRCA* WT and *BRCA1* mutant tumors. Cell populations were classified using combinations of positive and negative markers as detailed in the Methods and in Supplementary Figure 2B. **(C-E)** Quantification of the percentage of **(C)** non-immune stromal cells (EPCAM^-^/PAX8^-^/CD45^-^), **(D)** cancer cells and **(E)** immune cells relative to total cell count per sample, based on the MxIF staining. (**F-H**) Quantification of **(F)** myCAFs, **(G)** mesothelial cells and **(H)** iCAFs as a percentage of the total non-immune stromal cells per sample. **(I)** Median distance between cancer cells and myCAFs, iCAFs, or mesothelial cells across tumors, stratified by *BRCA* status. **(J-L)** Percentage of proximal cancer-stroma interactions involving **(J)** myCAFs, **(K)** iCAFs or **(L)** mesothelial cells, compared across *BRCA* groups and expressed as a percentage of all cancer-stroma interactions involving these three populations per sample. Proximal interactions were defined as a distance of ≤30μm between cell centroids. **(M)** Representative Movat pentachrome stained FFPE HGSOC sections. Scale bar = 100μm. **(N-O)** Pixel-based quantification of **(N)** collagen and **(O)** hyaluronic acid as a percentage of the total classified tissue area, based on the pentachrome staining. Data are presented as mean ± SEM. Statistical comparisons in (C-H) and (N-O) were performed by linear regression on per-sample values with *BRCA* status as the predictor, with proportions logit transformed; *BRCA1*- and *BRCA2*-mutant tumors were each compared with *BRCA* WT tumors, with Holm correction for the two comparisons. Comparisons in (J-L) were performed using the Kruskal-Wallis test followed by Dunn’s multiple comparisons test. For (I), differences among stromal populations were assessed using the Friedman test followed by pairwise Wilcoxon signed-rank tests. ns, not significant; \**p*<0.05, \*\**p*<0.01, \*\*\**p*<0.001.

To assess the robustness of these findings, we stained and analyzed an independent TMA cohort of 23 patients (14 *BRCA* WT and 9 *BRCA1/2* mutant; Supplementary Figure 2E, Supplementary Table 6). Consistent with the primary MxIF cohort, both the iCAF/myCAF and mesothelial cell/ myCAF ratios were significantly higher in *BRCA1/2* mutant tumors than in *BRCA* WT tumors (Supplementary Figure 2F-G). We next examined the spatial organization of these stromal populations in the MxIF samples. myCAFs are known to typically localize closer to cancer cells, whereas iCAFs occupy more distal regions ^11^. This spatial organization was conserved in HGSOC, across *BRCA* groups (Figure 2I). However, the relative proximity of stromal subtypes to cancer cells (defined as a centroid-to-centroid distance of ≤ 30 μm, see methods), differed according to *BRCA* status. In *BRCA*-WT tumors, cancer cells were more frequently found in proximity to myCAFs (Figure 2J), whereas in *BRCA1-*mutant tumors cancer cells were more frequently found in proximity to iCAFs (Figure 2K). Despite the increased abundance of mesothelial cells in *BRCA1*-mutant tumors, their relative representation in proximity to cancer cells did not differ between groups (Figure 2L).

Given the central role of myCAFs in the production and remodeling of fibrillar extracellular matrix (ECM), we next examined whether their reduced abundance in *BRCA1* mutant tumors was accompanied by differences in ECM composition. Pentachrome staining of sections from 29 FFPE samples, enabling visualization of collagen, hyaluronic acid, elastin and acidic mucins, revealed significantly lower levels of collagen and hyaluronic acid in both *BRCA1-* and *BRCA2-*mutant tumors compared to *BRCA*-WT tumors (Figure 2M-O). In contrast, acidic mucin levels were elevated in *BRCA1*-mutant tumors compared to *BRCA*-WT tumors (Supplementary Figure 2H-I). Reduced collagen abundance remained associated with both *BRCA1* and *BRCA2* mutations after adjustment for anatomical site (Supplementary Table 1). Hyaluronic acid was more abundant in omental than adnexal tumors, and after adjustment for anatomical site remained significantly reduced in *BRCA2*-mutant, but not *BRCA1*-mutant, tumors (Supplementary Table 1).

Consistent with the reduced collagen abundance, immunofluorescent staining for fibronectin-1 demonstrated increased expression in *BRCA* WT compared to *BRCA1* mutant tumors (Supplementary Figure 2J-K). Assessment of collagen organization by two-photon imaging and TWOMBLI analysis ^51^ revealed no significant differences between groups, suggesting that *BRCA* status is associated with differences in ECM abundance rather than organization (Supplementary Figure 2L-M). Together, these findings demonstrate that *BRCA1*-mutant tumors exhibit a distinct stromal composition characterized by increased mesothelial cells and iCAFs and reduced myCAF abundance, while reduced fibrillar ECM deposition is observed in both *BRCA1*- and *BRCA2*-mutant tumors.

### *BRCA1* mutant cancer cells exhibit increased oxidative phosphorylation associated with reduced TGFβ signaling in the TME

The altered stromal landscape observed in *BRCA1*-mutated tumors prompted us to investigate cancer-cell intrinsic pathways that may contribute to stromal reprogramming. We therefore analyzed the cancer cell compartment of the Vazquez-Garcia et al. HGSOC scRNA-seq dataset ^6^ and compared pathway activity across *BRCA* WT, *BRCA1*-mutant, *BRCA2*-mutant, and HRD *BRCA* WT tumors. Hallmark pathway analysis revealed broad differences between the groups, with *BRCA1*-mutant cancer cells displaying increased metabolic and stress-associated programs, including oxidative phosphorylation (OXPHOS), fatty acid metabolism (FAM), reactive oxygen species (ROS), and MYC target pathways (Supplementary Figure 3A, Supplementary Table 4). In contrast, TGFβ signaling, a major inducer of the myCAF phenotype ^63^, was significantly enriched in *BRCA* WT compared with *BRCA1*-mutant cancer cells (Figure 3A). To explore the relationship between TGFβ signaling and other cancer cell programs, we correlated TGFβ pathway activity with all Hallmark pathways across patients, independent of *BRCA* status. OXPHOS, adipogenesis, and FAM showed the strongest negative associations with TGFβ signaling (Figure 3B). Consistent with this inverse relationship, *BRCA1* mutant cancer cells exhibited significantly higher MYC target activity, OXPHOS and FAM compared with *BRCA* WT cancer cells (Figure 3C-E). *BRCA1* mutant cells also exhibited enrichment in interferon α and interferon γ response programs, a feature shared with HRD *BRCA* WT tumors (Supplementary Figure 3A).

**Figure 3.**
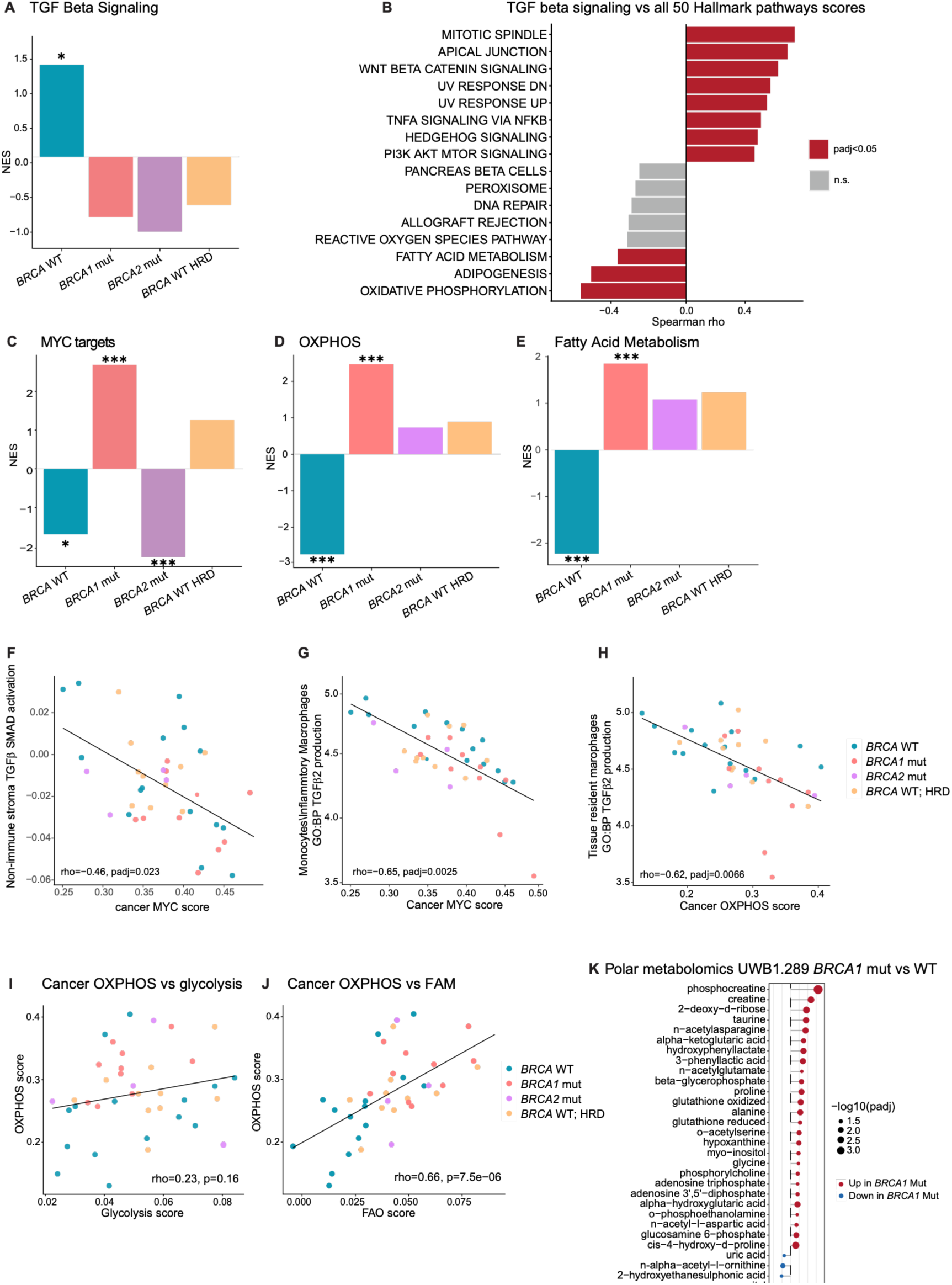
Increased OXPHOS in *BRCA1*-mutant cancer cells is associated with reduced TGFβ signaling in the tumor microenvironment. **(A-J)** Analyses of the cancer, stromal, and immune cell compartments from the Vázquez-García et al. HGSOC scRNA-seq dataset ^6^. (**A)** Gene set enrichment analysis (GSEA) of TGFβ signaling in cancer cells across *BRCA* groups. **(B)** Spearman correlation (ρ) between cancer cell TGFβ signaling scores and all Hallmark pathway scores across patients. **(C-E)** GSEA of **(C)** MYC targets, **(D)** oxidative phosphorylation (OXPHOS), and **(E)** fatty acid metabolism (FAM) in cancer cells across *BRCA* groups. **(F)** Spearman correlation between TGFβ SMAD activation in the mesenchymal stromal compartment and cancer cell MYC activity score. **(G)** Spearman correlation between TGFβ2 production score in monocytes/inflammatory macrophages and cancer cell MYC activation score. **(H)** Spearman correlation between TGFβ2 production score in tissue-resident macrophages and cancer cell OXPHOS activity score. **(I-J)** Spearman correlation between cancer cell OXPHOS activity and **(I)** glycolysis or **(J)** FAM across patients. In **(F–J)**, each point represents one patient and is colored according to *BRCA* status; Spearman’s ρ and adjusted *p* values are indicated. For **(B, F–J)**, associations were assessed using Spearman rank correlation with BH-FDR correction. **(K)** Polar metabolomic profiling of UWB1.289 *BRCA1*-mutant vs their isogenic *BRCA1*-reconstituted counterparts, showing log2 fold changes in metabolite abundance. For (A, C-E), differential expression was performed on per-patient pseudo-bulk profiles using the limma-voom pipeline ^43^ with empirical Bayes moderated t-test followed by GSEA and BH FDR correction. For (K), statistical significance was determined using Welch’s t-test with BH FDR correction. ns, not significant; * p<0.05, *** p<0.001.

We next asked whether these cancer cell-intrinsic programs were associated with TGFβ signaling in the TME. TGFβ signaling was also significantly reduced in myCAFs from *BRCA1*-mutant tumors, whereas it was enriched in myCAFs from *BRCA2*-mutant tumors, indicating that the *BRCA1*-associated reduction in TGFβ-related activity extends to the stromal compartment (Supplementary Figure 3B). Consistent with this, cancer cell MYC activity negatively correlated with TGFβ-SMAD activation in the mesenchymal stroma (Figure 3F) and with TGFβ2 production scores in monocytes/inflammatory macrophages (Figure 3G, Supplementary Figure 3C-D, Supplementary Table 4). Similarly, cancer cell OXPHOS activity negatively correlated with TGFβ2 production in tissue-resident macrophages (Figure 3H, Supplementary Figure 3C-D). Thus, increased MYC and metabolic activity in cancer cells were associated with reduced TGFβ-related programs across multiple compartments of the TME, consistent with the reduced myCAF phenotype observed in *BRCA1*-mutant tumors.

To further characterize the metabolic state associated with *BRCA1* mutations, we examined the relationship between OXPHOS and other metabolic pathways across the patient cohort. OXPHOS activity was not significantly correlated with glycolysis (Figure 3I) but showed a strong positive correlation with FAM (Figure 3J), linking elevated OXPHOS to fatty acid metabolism in these tumors.

To experimentally examine the metabolic phenotype identified in the patient data, we utilized the UWB1.289 cell line derived from a *BRCA1* mutated HGSOC tumor, together with its isogenic *BRCA1*-reconstituted counterpart ^64^, and performed polar metabolomic profiling of the two lines. *BRCA1*-mutant cells exhibited significant accumulation of creatine, phosphocreatine, and both oxidized and reduced glutathione, whereas glycolysis-related metabolites remained largely unchanged between the two cell lines (Figure 3K; Supplementary Table 7). These findings support a distinct metabolic state in *BRCA1*-mutant HGSOC cells characterized by alterations in metabolites associated with cellular energetics and redox homeostasis.

Together, our patient and experimental data identify a *BRCA1*-associated cancer cell state characterized by increased MYC activity, OXPHOS and fatty acid metabolism, coupled with reduced TGFβ signaling. The inverse association of these cancer cell programs with TGFβ-related signaling in stromal and immune populations suggests a potential connection between *BRCA1*-associated metabolic states and the altered stromal landscape observed in these tumors.

### *BRCA1* mutant cancer cells promote inflammatory responses in mesenchymal stromal and mesothelial cells

We next sought to determine whether *BRCA1*-mutant cancer cells can functionally alter inflammatory signaling in non-immune stromal cells. Analysis of the HGSOC patient scRNA-seq data revealed strong positive correlations between stromal NF-κB activity and both ROS and NRF2 activity (Figure 4A-B). Given the established coupling between oxidative stress and NF-κB-mediated inflammatory signaling ^65–67^, these findings linked oxidative stress-associated programs with the inflammatory stromal state observed in HGSOC.

**Figure 4.**
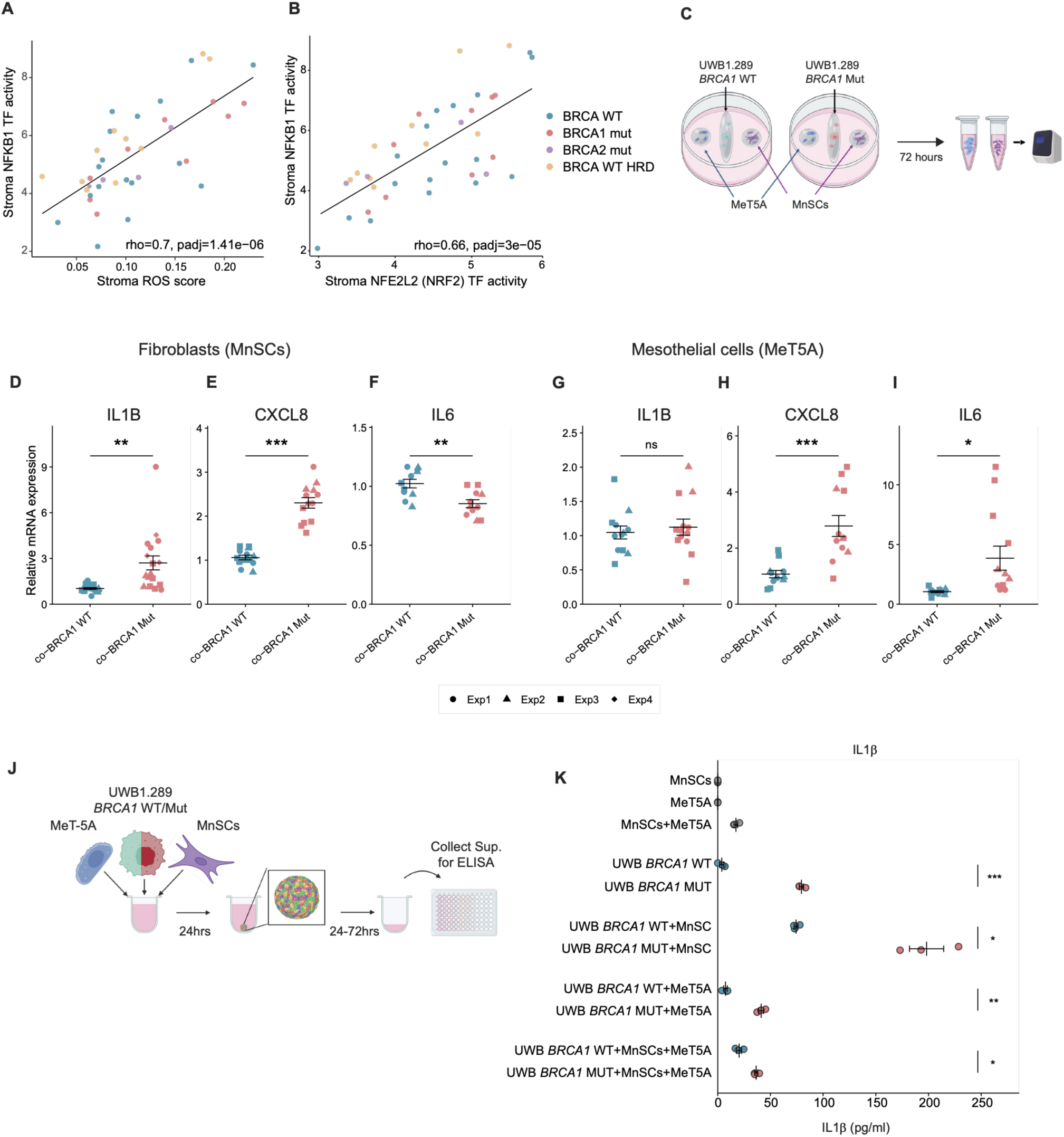
Stromal inflammatory signaling is associated with oxidative stress in HGSOC and induced by *BRCA1*-mutant cancer cells. **(A-B)** Analysis of the mesenchymal stromal compartment from the Vazquez-Garcia et al. HGSOC scRNA-seq dataset ^6^. Spearman correlation between stromal NF-κB1 transcription factor (TF) activity and **(A)** reactive oxygen species (ROS) pathway activity or **(B)** NRF2 (*NFE2L2*) TF activity across patients. Each point represents one patient and is colored according to *BRCA* status; Spearman’s ρ and adjusted *p* values are indicated. **(C)** Experimental scheme of the non-contact 3D tri-culture system in which MnSCs, MeT5A mesothelial cells, and either UWB1.289 *BRCA1* mutant cells or their isogenic *BRCA1* reconstituted (*BRCA1*-WT) counterparts were embedded separately in Matrigel and cultured in shared medium for 72h. **(D-I)** Relative mRNA expression levels of *IL1B*, *CXCL8* and *IL6* in MnSCs (D–F) and MeT5A cells (G–I) following 72h of tri-culture. Dots represent technical replicates; colours indicate genotype and shapes indicate independent experiments (n = 4 for D, n = 3 for E–I). Bars represent mean ± SEM. p-values were calculated with a Welch t test. **(J)** Experimental scheme of the 3D assembloid system comprising UWB1.289 cancer cells, MnSCs, and MeT-5A cells cultured alone or in the indicated combinations, followed by collection of conditioned medium for ELISA. **(K)** ELISA quantification of secreted IL1β after 72 hours of incubation from the indicated mono-, co-, and tri-culture assembloids. Dots represent wells; bars represent mean ± SEM. *BRCA1*-MUT and *BRCA1*-WT were compared within each culture condition by a Welch contrast, with Holm correction across conditions. The expreiment was repeated 3 times, a representative experiment is shown. ns, not significant; \**p*<0.05, \*\**p*<0.01, \*\*\**p*<0.001.

To experimentally test whether *BRCA1* status in cancer cells influences stromal inflammatory programs we established an in-vitro 3D non-contact tri-culture system comprising primary *BRCA* WT Menstrual blood derived stromal cells (MnSCs), MeT-5A mesothelial cells, and either UWB1.289 *BRCA1*-mutant ovarian cancer cells or their isogenic *BRCA1*-reconstituted counterpart (Figure 4C and Supplementary Figure 4; see methods for details). Both mesothelial cells and MnSCs exhibited inflammatory transcriptional responses when exposed to *BRCA1*-mutant compared with *BRCA1*-reconstituted cancer cells. Specifically, MnSCs upregulated *IL1B* and *CXCL8*, while *IL6* was downregulated (Figure 4D-F), and mesothelial cells upregulated *CXCL8*, and *IL6*, while *IL1B* remained unchanged (Figure 4G-I).

To validate the findings at the protein level and assess the contribution of individual cell populations to the inflammatory milieu, we established 3D assembloids containing cancer cells, MnSCs and mesothelial cells in different combinations (Figure 4J, see methods). *BRCA1*-mutant cancer cells cultured alone secreted significantly higher levels of IL1β than their *BRCA1*-reconstituted counterparts and a similar trend was observed for IL6 and IL8, supporting an intrinsic inflammatory secretory phenotype (Figure 4K and Supplementary Figure 4E). Coculture with stromal cells further modulated cytokine secretion in a cell-type and cytokine-dependent manner. Specifically, co-cultures of MnSCs with cancer cells increased IL1β secretion, whereas this increase was lost in the presence of MeT-5A cells. Within each culture condition, however, cultures containing *BRCA1*-mutant cancer cells exhibited significantly higher IL1β secretion than matched cultures containing *BRCA1*-reconstituted cells (Figure 4K). IL6 and IL8 secretion showed more variable patterns across culture conditions (Supplementary Figure 4E).

Together, these experiments demonstrate that *BRCA1*-mutant HGSOC cells exhibit an intrinsically inflammatory secretory phenotype and induce inflammatory transcriptional responses in both MnSCs and mesothelial cells, supporting a cancer cell-intrinsic contribution to the inflammatory stromal phenotype observed in *BRCA1*-mutant tumors.

## Discussion

Tumor microenvironments are shaped by organ context and cancer cell genotype, yet how these major determinants interact to establish stromal states remains poorly understood. A central question is whether specific cancer-cell mutations impose shared microenvironmental programs across organs, or whether their effects are primarily dictated by organ-specific features. *BRCA1/2* mutations provide a particularly informative setting in which to address this question, as they drive tumors in several organs^68–70^ with distinct stromal architectures and are already known to influence therapeutic response through cancer cell-intrinsic mechanisms^71^. Our previous studies in breast and pancreatic cancer suggested that *BRCA* mutations are also associated with distinct stromal compositions ^14,22^, raising the possibility of a conserved, non-cell-autonomous effect of *BRCA* loss across tumor types. Here, by examining HGSOC, we identify both shared and organ-specific features of this response. *BRCA1*-mutant HGSOC recapitulates a shift away from a myCAF- and fibrillar ECM-rich stroma toward inflammatory stromal states, while revealing prominent enrichment of inflammatory mesothelial cells as a distinctive feature of the ovarian microenvironment. This stromal phenotype remained evident across HGSOC anatomical sites. In addition, we identify a *BRCA1*-associated metabolic and redox cancer-cell state linked to stromal inflammatory reprogramming, providing a potential mechanistic basis for these non-cell-autonomous effects.

A distinctive feature of the HGSOC stromal landscape is the unusually high representation of mesothelial cells and their expression of inflammatory programs more commonly associated with iCAFs. Mesothelial cells constituted the second-largest mesenchymal population across two independent HGSOC cohorts and exhibited prominent inflammatory and antigen-presentation-associated transcriptional programs, whereas canonical iCAFs represented a comparatively small population. This finding suggests that similar functional states may be achieved by different stromal populations depending on cellular repertoire and anatomical constraints of a given organ. This may be particularly relevant in HGSOC, which disseminates throughout the peritoneal cavity and omentum and therefore extensively interacts with mesothelial surfaces^72,73^. Mesothelial cells can acquire diverse phenotypic states in response to their microenvironment ^57–61^. In HGSOC, their abundance and plasticity may provide a readily available source of inflammatory stroma, potentially reducing the requirement for expansion or recruitment of canonical iCAFs. More broadly, these findings support a model in which organ context determines which stromal populations are available to respond to cancer-derived signals, while related functional programs can emerge from different cellular substrates.

Within this organ-dependent stromal architecture, we observe a *BRCA*-associated shift from an ECM- and myCAF-rich stroma toward inflammatory stromal populations. This pattern parallels our previous findings in PDAC, where *BRCA1/2*-mutant tumors were enriched in inflammatory CAFs relative to myCAFs, and these changes were accompanied by alterations in the ECM ^22^. In breast cancer, we similarly found an increased ratio of S100A4^+^ apCAFs to PDPN^+^ CAFs in *BRCA1/2*-mutant tumors ^14^, and an independent scRNA-seq study identified enrichment of iCAFs in *BRCA1*-mutant breast tumors ^23^. Thus, across breast, pancreatic, and ovarian cancer, *BRCA* mutations are repeatedly associated with reduced myofibroblastic features and increased representation of inflammatory or immune-regulatory stromal states, suggesting a shared *BRCA*-associated program of stromal remodeling across organs. The prominent mesothelial population in HGSOC may therefore represent an organ-specific implementation of this broader stromal program.

But how do *BRCA* mutations in cancer cells shape stromal states? Our findings point to metabolic and redox reprogramming as a potential mechanism linking *BRCA1* status in cancer cells to changes in the surrounding stroma. In patients, *BRCA1*-mutant cancer cells exhibited increased OXPHOS, fatty acid metabolism, MYC activity and oxidative stress-associated transcriptional programs, accompanied by reduced signaling of TGFβ - a major determinant of myCAF differentiation that can antagonize inflammatory CAF programs ^63^. Indeed, TGFβ signaling was inversely correlated with OXPHOS, fatty acid metabolism and adipogenesis across patients, and this inverse association extended across cellular compartments, as cancer cell MYC and OXPHOS activity associated with reduced TGFβ-related programs also in neighboring stromal and immune populations. Consistent with these patient-derived transcriptional findings, metabolomic profiling of the isogenic *BRCA1*-mutant HGSOC cell line and its *BRCA1*-reconstituted counterpart independently supported alterations in cellular energetics and redox homeostasis.

In parallel, within the stromal compartment, NF-κB activity correlated with ROS and NRF2 programs, linking oxidative stress-associated signaling to the inflammatory stromal phenotype observed in the patient tumors. This relationship is supported by earlier work using BRCA1-deficient ovarian cancer cells, which showed that cancer cell-derived ROS can induce oxidative stress and NF-κB activation in neighboring fibroblasts ^74^. Our 3D non-contact and assembloid models extend this concept beyond NF-κB activation, revealing a broad multicellular inflammatory response to *BRCA1*-mutant HGSOC cells that encompasses both WT MnSCs and mesothelial cells and is reflected in altered cytokine and chemokine expression and secretion. Notably, these responses were induced in WT stromal cells, further supporting our previous findings in pancreatic cancer ^22^ that BRCA loss in cancer cells is sufficient to drive inflammatory reprogramming of neighboring WT stroma. Together, these findings suggest that reduced TGFβ signaling and enhanced metabolic/redox-associated inflammatory signaling may contribute to the shift from myofibroblastic toward inflammatory stromal states in *BRCA1*-mutant HGSOC.

The most pronounced changes in stromal-cell composition we found in this study were in *BRCA1*-mutant tumors, whereas reduced collagen abundance was shared by *BRCA1-* and *BRCA2-*mutant tumors. The *BRCA2* phenotype was more complex: myCAF abundance showed an intermediate reduction, while TGFβ signaling was enriched rather than depleted in *BRCA2*-mutant myCAFs despite the pronounced loss of fibrillar ECM, indicating that changes in stromal-cell state and ECM abundance do not necessarily track together. This differs from our previous studies in breast and pancreatic cancer, where both *BRCA1* and *BRCA2* mutants showed similarly altered stromal compositions ^14,22^. Although BRCA1 and BRCA2 both function in homologous recombination, their cellular roles are not equivalent ^75^. BRCA1 has broader functions in transcriptional regulation, ubiquitin signaling, and cellular stress responses, including direct regulation of MYC^26^ and NRF2^24^, whereas BRCA2 functions more directly in RAD51-mediated homologous recombination and replication fork protection^75,76^. The increased MYC activity observed here aligns with earlier reports that BRCA1 can physically interact with MYC and repress MYC-dependent transcription ^26,77^. BRCA1 also promotes NRF2-dependent antioxidant signaling, whereas BRCA1 loss impairs antioxidant responses and results in increased intracellular ROS ^24^. Moreover, cancer cell-intrinsic ROS signaling has been shown to influence the immune microenvironment in models of *BRCA1*-deficient breast cancer through AhR-dependent chemokine production and recruitment of tumor-promoting myeloid cells ^78^. More broadly, BRCA1 and BRCA2 deficiency have been shown to generate distinct tumor-immune microenvironments, with differences in both innate and adaptive immune programs and compositions ^6,79^. These gene-specific functions may therefore contribute to distinct non-cell-autonomous effects on the TME and could underlie the more pronounced inflammatory stromal phenotype associated with *BRCA1* mutatations in HGSOC.

The conservation of BRCA-associated stromal features across tumor types may also have therapeutic implications. *BRCA1/2* mutations and HRD already define cancer cell-intrinsic vulnerabilities that can be therapeutically exploited across organs, most notably through platinum-based therapies and PARP inhibition ^71,80^. Our findings raise the possibility that *BRCA* mutations may similarly share microenvironmental vulnerabilities. The recurrent shift away from myofibroblastic stroma toward inflammatory or immune-regulatory stromal states across breast, pancreatic and ovarian cancers suggests that stromal pathways found to be therapeutically actionable in one *BRCA*-associated cancer might merit evaluation in others, even when the cellular populations implementing these programs differ between organs. The potential clinical relevance of genotype-associated stromal states is supported by recent work in HGSOC showing that a genomic-instability-induced POSTN^+^ myCAF subset limits PARP inhibitor efficacy ^81^. Thus, conserved non-cell-autonomous consequences of *BRCA* mutations may provide opportunities for therapeutic strategies that extend across conventional organ boundaries.

Together, our findings establish cancer-cell genotype and organ context as interacting determinants of stromal state. Across breast, pancreatic and ovarian cancers, *BRCA* mutations are associated with a recurring shift away from myofibroblastic stroma toward inflammatory or immune-regulatory stromal states, while the cellular populations implementing this program reflect the architecture of the organ in which the tumor develops. In HGSOC, this is manifested by the prominent contribution of inflammatory mesothelial cells and is associated with metabolic and redox reprogramming of *BRCA1*-mutant cancer cells. These findings broaden the consequences of *BRCA* mutations beyond cancer cell-intrinsic DNA repair defects and identify stromal remodeling as a conserved component of *BRCA*-associated cancer biology.

