## Supplementary material for "*BRCA1* mutations drive conserved stromal remodeling and distinctive mesothelial enrichment in high-grade serous ovarian cancer": Supp Figures

### Lavon et al Supplementary Figures

This file contains 4 Supplementary Figures and their corresponding legends

Lavon et al_Supplementary Figure 1

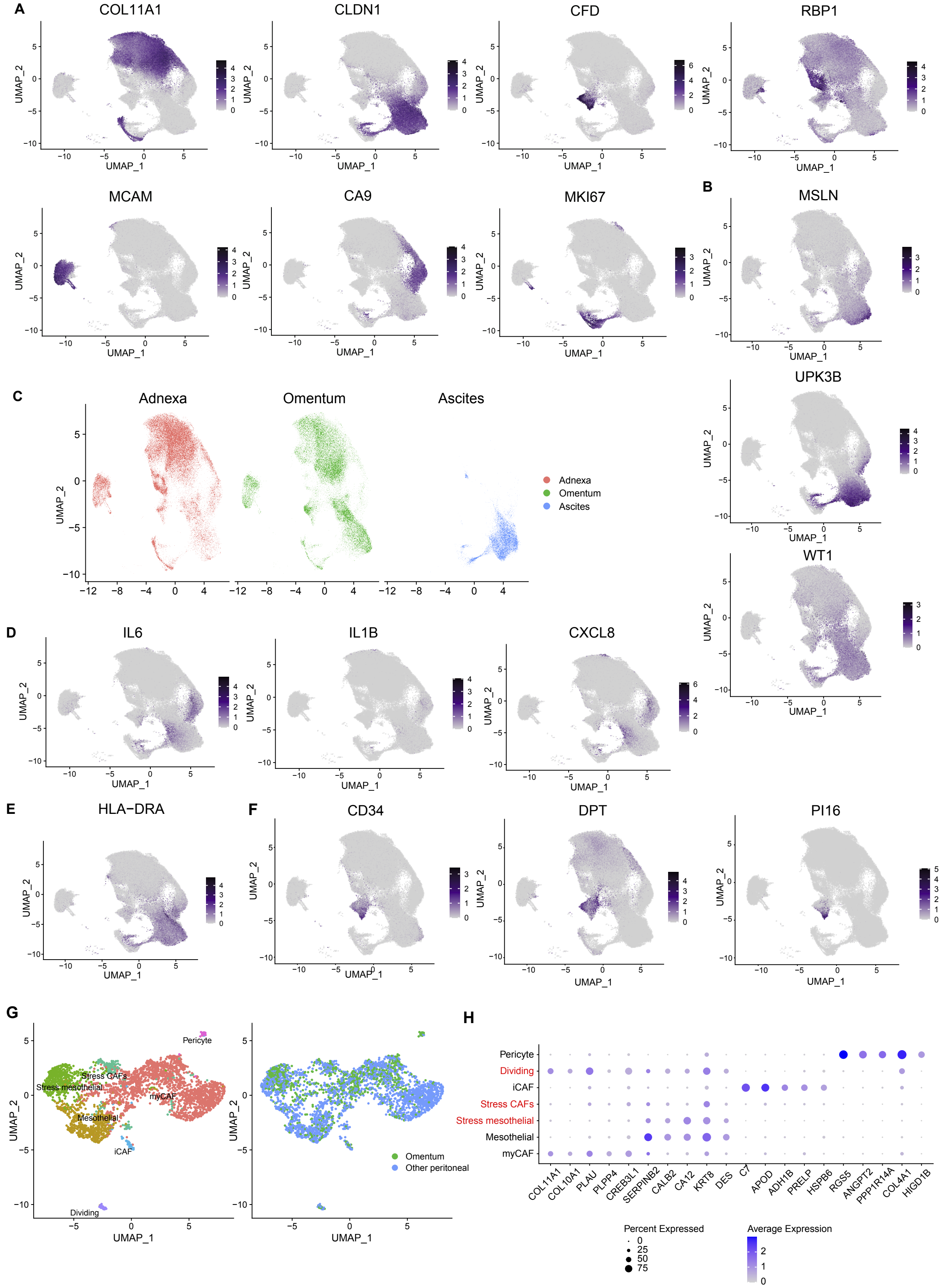

**Supplementary Figure 1. Transcriptional characterization and independent validation of mesothelial cells as a prominent stromal population in HGSOC. (A)** Feature plots showing expression on the mesenchymal cells UMAP of representative UEGs for each major stromal population, and representative markers of the two cell state-defined clusters from the Vazquez-Garcia et al. scRNA-seq dataset [6] : *COL11A1* (myCAFs), *CLDN1* (mesothelial cells), *CFD* (iCAFs), *RBP1* (resident ovarian fibroblasts), *MCAM* (pericytes), *CA9* (hypoxic stroma), and *MKI67* (dividing cells). **(B)** Feature plots showing expression of the canonical mesothelial genes *MSLN, UPK3B and WT1*. **(C)** UMAP visualization of the mesenchymal cells from the Vazquez-Garcia et al. scRNA-seq dataset [6] colored by tumor site. **(D)** Feature plots showing expression of the inflammatory cytokine and chemokine genes *IL6*, *IL1B*, *CXCL8*. **(E)** Feature plot showing expression of the MHC-II gene *HLA-DRA*. **(F)** Feature plots showing expression of the fibroblast progenitor-associated genes *CD34*, *DPT*, and *PI16*. **(G-H)** Analysis of the mesenchymal compartment from the Zhang et al. scRNA-seq dataset [35], comprising 3,354 cells from 11 patients. **(G)** UMAP visualization of mesenchymal cells analyzed using Seurat and colored by stromal population (left) and by tumor site (right). **(H)** Dot plot displaying the top five UEGs for each major stromal population, defined using the U-method algorithm, omitting Stress mesothelial, Stress CAFs and Dividing clusters (colored in red).

Lavon et al_Supplementary Figure 2

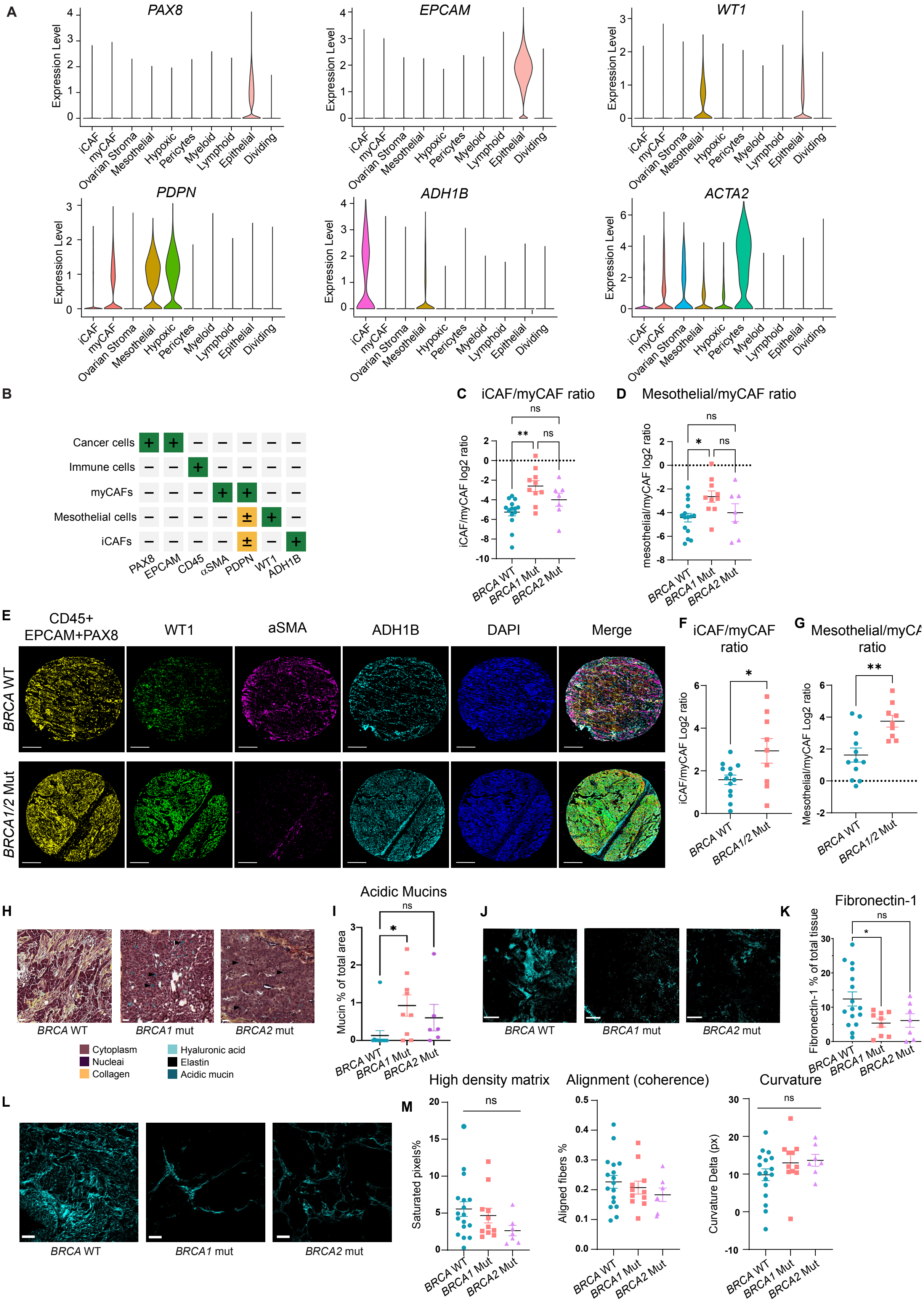

**Supplementary Figure 2. MxIF cell classification and an independent HGSOC cohort validate mesothelial and iCAF enrichment in *BRCA*-mutant tumors. (A)** mRNA expression levels of the selected MxIF protein markers across mesenchymal, immune and cancer cell populations in the Vazquez-Garcia et al. scRNA-seq dataset [6]. **(B)** Schematic of the hierarchical classification strategy employed to assign cell identities from MxIF images based on combinations of positive and negative protein markers. **(C-D)** Log2 ratios of **(C)** iCAF/myCAF and **(D)** Mesothelial cell/myCAF abundance across *BRCA* groups in the primary HGSOC cohort shown in Figure 2. **(E)** Representative MxIF images from an independent HGSOC tissue microarray (TMA) validation cohort. Scale bar = 200μm. **(F-G)** Log2 ratios of **(F)** iCAF/myCAF and **(G)** mesothelial cell/myCAF abundance in *BRCA* WT and *BRCA1/2*-mutant tumors from the independent TMA cohort comprised of samples from n=14 *BRCA* WT patients, and n=9 *BRCA1/2* patients. **(H)** Representative Movat pentachrome-stained sections showing acidic mucins (deep blue; arrows) across *BRCA* groups. N=13 *BRCA* WT patients, n=9 *BRCA1* mut patients, and n=7 *BRCA2* mut patients. Scale bar = 20μm. (**I**) Pixel-based quantification of acidic mucins as a percentage of total classified tissue area. **(J)** Representative fibronectin-1 immunofluorescence images across *BRCA* groups. Scale bar=500μm. **(K)** Pixel-based quantification of fibronectin-1-positive area as a percentage of total tissue area. **(L)** Representative second harmonic generation (SHG) images of fibrillar collagen across the *BRCA* groups. n= 16 *BRCA* WT patients, n=10 *BRCA1* mut patients, and n=7 *BRCA2* mut patients. Scale bar=50μm. **(M)** Quantification of fibrillar collagen density, alignment and curvature using TWOMBLI [51]. Statistical comparisons in (C-D) and (I) were performed using linear regression on per-sample values (log2 ratios analyzed directly, acidic mucin area logit transformed), comparing *BRCA1*- and *BRCA2*-mutant tumors with *BRCA* WT tumors with Holm correction for the two comparisons. (F-G) were compared using the Mann-Whitney test, and (K, M) using the Kruskal-Wallis test followed by Dunn’s multiple comparisons test. ns, not significant; $*p<0.05$, $**p<0.01$, $***p<0.001$

Lavon et al_Supplementary Figure 3

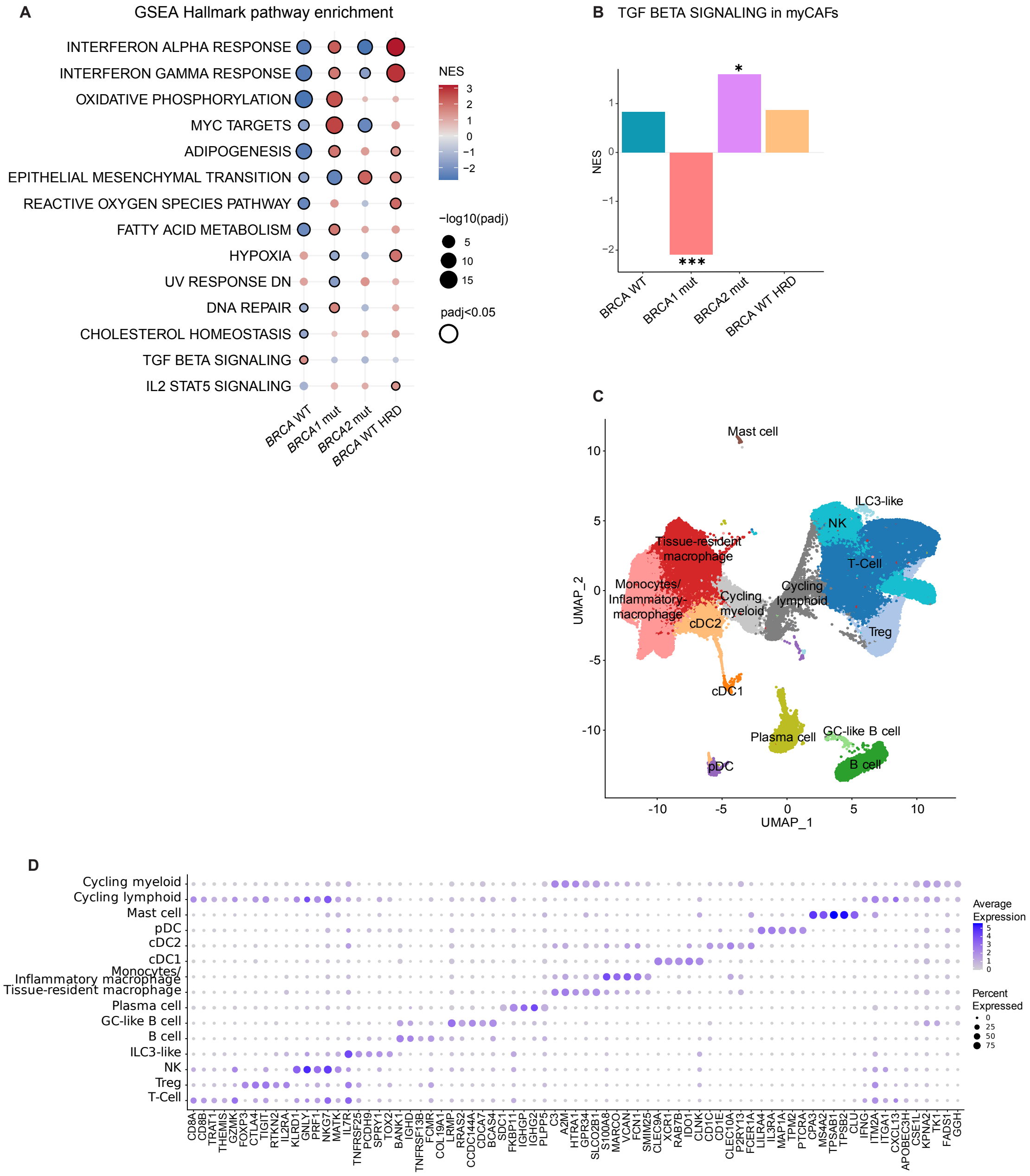


**Supplementary Figure 3. *BRCA1*-mutant cancer cells exhibit inflammatory, oxidative, and MYC-associated programs, whereas TGFβ signaling is enriched in *BRCA* WT HGSOC. (A)** GSEA of Hallmark pathways using MSigDB in cancer cells from the Vazquez-Garcia et al. scRNA-seq data set [6] across the *BRCA* groups. For each group, differential expression was performed against the pooled remaining three groups using the limma-voom pipeline [43] with empirical Bayes moderation, followed by GSEA and Benjamini–Hochberg false discovery rate (BH-FDR) correction. Only pathways reaching statistical significance in at least one *BRCA* group are displayed. **(B)** Gene set enrichment analysis (GSEA) of TGFβ signaling in myCAFs across *BRCA* groups. **(C)** Subclustering using Seurat and UMAP visualization of 497,240 immune cells integrated from 41 patients of the Vazquez-Garcia et al. scRNA-seq data set, colored by immune cell lineage. **(D)** Dot plot displaying the top five uniquely expressed genes (UEGs) for each lineage, defined using the U-method algorithm. ns, not significant; *$p<0.05$, **$p<0.01$, ***$p<0.001$

Lavon et al_Supplementary Figure 4

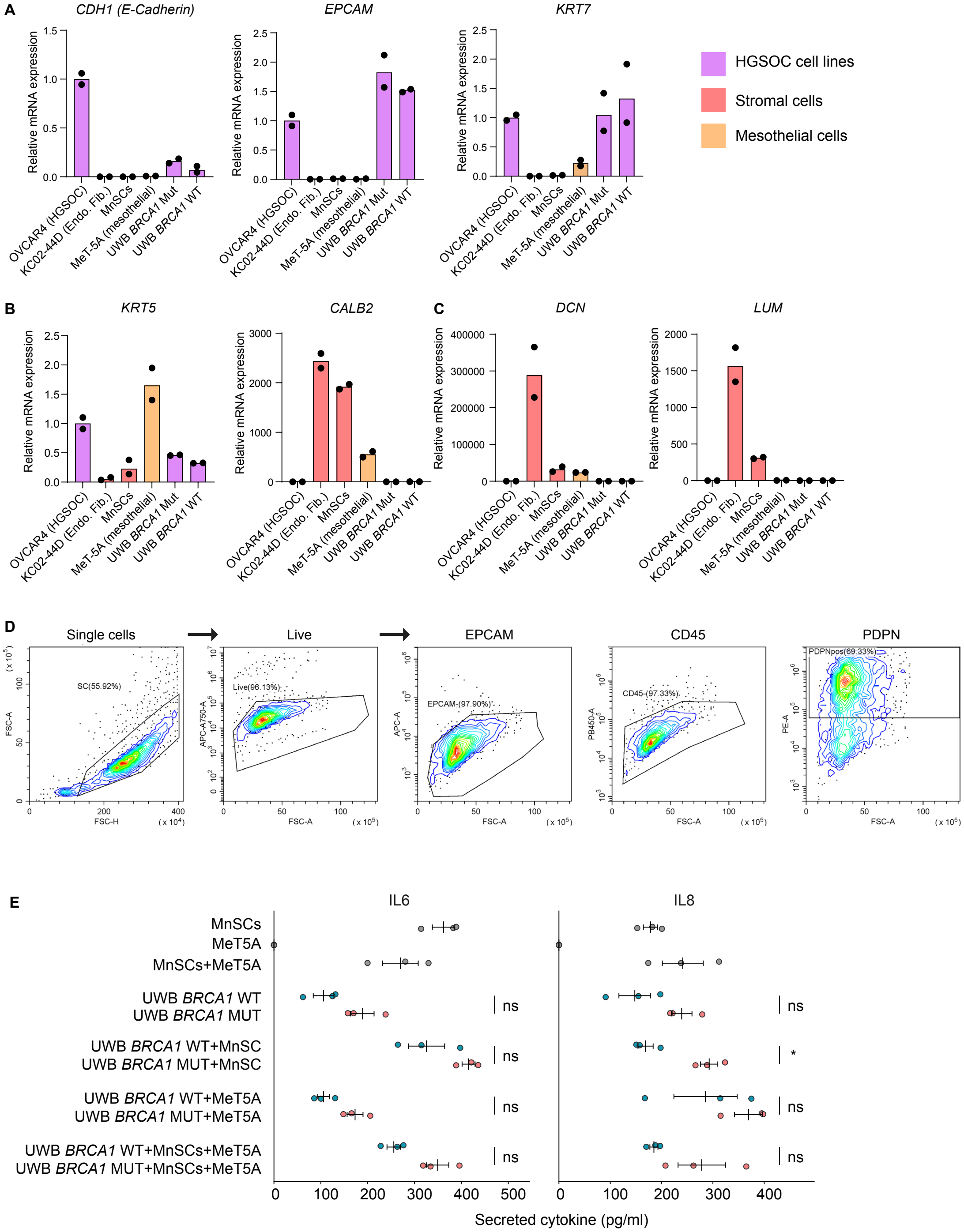


**Supplementary Figure 4. Validation of stromal identity of MnSCs and mesothelial identity of MeT5A cells. (A-D)** qRT-PCR analysis of epithelial, mesothelial, and stromal marker expression across OVCAR4 HGSOC cells, KC02-44D endometrial fibroblasts, MnSCs, MeT5A mesothelial cells, UWB1.289 *BRCA1* mutant and *BRCA1*-reconstituted (UWB *BRCA1* WT) HGSOC cells. Panels display relative mRNA expression of (**A**) epithelial markers *CDH1, EPCAM* and *CK7*, (**B**) mesothelial markers *CK5* and *CALB2* and (**C**) stromal markers *DCN* and *LUM.* **(D)** Representative flow-cytometric analysis gating strategy for characterization of MnSCs. Following selection of single and viable cells (Zombie NIR dye was utilized for live/dead discrimination), MnSCs were assessed for EPCAM, CD45 and PDPN expression. **(E)** ELISA quantification of secreted IL6 after 72 hours of incubation (left) and IL8 after 24 hours of incubation (right) from the indicated mono-, co-, and tri-culture assembloids. Dots represent wells; bars represent mean ± SEM. *BRCA1*-MUT and *BRCA1*-WT were compared within each culture condition by a Welch contrast, with Holm correction across conditions. The experiment was repeated 3 times, a representative experiment is shown. ns, not significant; *$p<0.05$, **$p<0.01$, ***$p<0.001$.
